# A pan-cancer harmonized multi-omic drug response dataset for cell lines, organoids, and xenografts

**DOI:** 10.64898/2026.12.16.773118

**Authors:** Jeremy Jacobson, Yannick Mahlich, Natasha Koussa, Sara Jones, Ruby Fore, Marissa Andrews, Alexandria Im, Yitan Zhu, M. Ryan Weil, Sara JC Gosline

**Author notes:** These authors contributed equally (Jeremy Jacobson, Yannick Mahlich).

## Abstract

Computational algorithms have the potential to improve outcome for cancer drug therapy by learning patient-specific patterns in molecular data measurements to predict which drugs are likely to reduce tumor growth. However, development of these algorithms is limited by the scattered state of the current available data for training and validation, and their accuracy is limited by the general focus on only one type of cancer model system. Toward this end, we introduce the Cancer Omics and Drug Experimental Response Dataset (CODERData) that includes a fully provenanced set of 18 harmonized datasets comprised of multi-omics and drug response across three types of cancer model systems: cell lines, patient-derived xenografts (PDX), and *ex vivo* organoid systems. Data is updated through our federated build process that retrieves and curates data from its original sources and is accessible through the coderdata Python package that enables data download, formatting, splitting, and basic machine learning integration. The datasets can be accessed via our package or by direct download at https://pnnl-compbio.github.io/coderdata/.

## Background & Summary

The field of precision oncology is premised on the hypothesis that each patient tumor has a unique set mutations or molecular patterns that, if druggable, can provide a specific treatment for that tumor^1^. Advances in biotechnology have enabled us to profile a tumor at the cell wide level, meaning that we can measure the sequence of every gene (genomics), abundance of every transcript (transcriptomics), expression level of thousands of protein (proteomics), and many other modifications to these molecules (DNA, RNA, and proteins) – all at the cell-wide level. In the field of precision oncology these ‘multiomic’ profiling efforts have been paired with high throughput drug screening measurements that enable us to search for molecular patterns that uniquely predict drug sensitivity^2–4^. The development of computational algorithms that attempt to predict a drug response based on molecular profile has exploded, with dozens if not hundreds of reported approaches^5,6^.

Despite the moderate success of these algorithms, there are two significant hurdles that have slowed down development of and reduced confidence in computational tools that predict drug response. First, the data required to train and test these are scattered across diverse locations and have each been processed individually, with different measurements, naming schemes, and file formats. For example, transcripts measured via RNA-sequencing can be reported as raw transcript counts, counts per million (CPM) or normalized across the length of the transcript and sequencing depth (FPKM and TPM)^7^. Drug sensitivity measurements are further complicated by the lack of consistent names across drugs: one study might use a compound name used in development while the next might use the proprietary name. Two resources have made substantial progress towards addressing this issue. PharmacoDB^8^ provides harmonized drug response and molecular data for ten cancer cell line screens, through an interactive web portal together with an automated platform dubbed ORCESTRA^9^, that combines the data into data packages digestible by the R programming language. Even these tools, however, require data reshaping and harmonization to integrate into a machine learning algorithm.

The second major hurdle is the limitation of experimental data, which is primarily derived from experiments on two-dimensional cancer “cell lines”: immortalized tumor cells that can grow in a petri dish indefinitely. Cell lines are an essential resource in cancer research as they provide a diverse library of tumors that have been well characterized and catalogued so that experiments can be repeated and verified^10^. However, there are pitfalls to these reliable models of cancer tumors, as cell line cultures can exhibit genetic and transcriptomic^13^ changes over time, and even drug sensitivity experiments that we are cataloging here show different responses in different laboratories^14^. Three-dimensional and *in vivo* models such as patient derived organoids (PDO)^15^, xenograft derived organoids (XDO)^16^, and patient derived xenografts (PDX)^17^ are growing in popularity as a reliable way to model drug response in a more realistic setting. Efforts such as the Human Cancer Models Initiative (HCMI)^18^ have worked to build a large library of *ex vivo* models to rectify this. However, these datasets also fall prey to the challenge of data cleaning alluded to above, limiting their use in the development of drug response prediction models.

To address these two hurdles in cancer drug response prediction and accelerate the development of future AI benchmarks, we introduce the Cancer Omics and Drug Experiment Response Dataset, CODERData, which harmonizes 18 distinct datasets (16 with drug response) into a unified format to build a total of 4,346,759 drug-sample combinations, depicted in Table 1. This resource can be used to compare drug responses across cancer systems, build predictive models of drug response from baseline molecular measurements, or benchmark existing algorithms with data from *ex vivo* or *in vivo* cancer models. CODERData rests on a reproducible federated build process, dubbed coderbuild, that retrieves each of the 18 datasets and reformats each one into the same text file-based format with a matched LinkML schema^19^ and identifier set across systems. We also introduce the coderdata Python package, which in addition to supporting data download and filtering also provides facile separation of data into training, test, and validation sets in a manner that can be leveraged by machine learning experts who might not be familiar with the nuances in cancer research. Together this resource will help further enable drug response prediction and drug repurposing studies in precision oncology research.

**Table 1:** Overview of datasets in coderdata. Coderdata contains drug response data from 16 different data sources, as well as 2 omics only datasets (hcmi and cptac). All datasets are separated by model type.

| **Dataset** | **Tumor tissue** | **Cell lines** | **3D tumor model** | **PDX tumor model** | **Samples** | **Drugs** | **Sample/Drug Combinations** |
|---|---|---|---|---|---|---|---|
| **ccle** |  | ● |  |  | 502 | 24 | 11,543 |
| **ctrpv2** |  | ● |  |  | 847 | 460 | 310,133 |
| **fimm** |  | ● |  |  | 52 | 52 | 2,663 |
| **gcsi** |  | ● |  |  | 570 | 43 | 13,229 |
| **gdscv1** |  | ● |  |  | 984 | 291 | 245,489 |
| **gdscv2** |  | ● |  |  | 806 | 169 | 113,964 |
| **nci60** |  | ● |  |  | 83 | 55,712 | 2,940,159 |
| **prism** |  | ● |  |  | 478 | 1,416 | 637,674 |
| **beataml** |  |  | ● |  | 1,022 | 164 | 62,707 |
| **pancreatic** |  |  | ● |  | 49 | 25 | 190 |
| **bladder** | ● |  | ● | ● | 134 | 50 | 3,300 |
| **sarcoma** |  |  | ● |  | 36 | 34 | 275 |
| **colorectal** | ● |  | ● |  | 61 | 10 | 140 |
| **liver** |  |  | ● |  | 62 | 76 | 4,453 |
| **mpnst** | ● |  | ● | ● | 133 | 39 | 2,736 |
| **novartis** |  |  |  | ● | 385 | 25 | 1,756 |
| **hcmi** | ● | ● | ● |  | 2,129 | 0 | 0 |
| **cptac** | ● |  |  |  | 1,139 | 0 | 0 |

**Table 2:** Harmonized tables available for each dataset. A filled cell indicates the corresponding {dataset}_{datatype} file is available. Mpnst additionally includes a drug-combination table (mpnst_combinations.tsv.gz). The ‘Dataset’ column’s citations reference primary papers while the datatype citations reference the data sources and online repositories.

| **Dataset** | **Samples** | **Transcript** | **Protein** | **Copy number** | **Mutations** | **Experiments** | **Drugs** | **Drug description** |
|---|---|---|---|---|---|---|---|---|
| **ccle<sup>2,20,22</sup>** | ●<sup>33,34,51</sup> | ●<sup>34</sup> | ●<sup>20</sup> | ●<sup>34</sup> | ●<sup>34</sup> | ●<sup>2</sup> | ●<sup>2,52</sup> | ●<sup>53,54,57</sup> |
| **ctrpv2<sup>23,24</sup>** | ●<sup>21,44</sup> | ●<sup>34</sup> | ●<sup>20</sup> | ●<sup>34</sup> | ●<sup>34</sup> | ●<sup>23–25</sup> | ●<sup>23–25,52</sup> | ●<sup>53,54,57</sup> |
| **fimm<sup>26,58</sup>** | ●<sup>33,34,51</sup> | ●<sup>34</sup> | ●<sup>20</sup> | ●<sup>34</sup> | ●<sup>34</sup> | ●<sup>26</sup> | ●<sup>26,52</sup> | ●<sup>53,54,57</sup> |
| **gcsi<sup>27,59</sup>** | ●<sup>33,34,51</sup> | ●<sup>34</sup> | ●<sup>20</sup> | ●<sup>34</sup> | ●<sup>34</sup> | ●<sup>27</sup> | ●<sup>27,52</sup> | ●<sup>53,54,57</sup> |
| **gdscv1<sup>3,4,28</sup>** | ●<sup>33,34,51</sup> | ●<sup>33</sup> | ●<sup>60</sup> | ●<sup>33</sup> | ●<sup>33</sup> | ●<sup>3,4,28</sup> | ●<sup>3,4,28,52</sup> | ●<sup>53,54,57</sup> |
| **gdscv2<sup>3,4,28</sup>** | ●<sup>33,34,51</sup> | ●<sup>33</sup> | ●<sup>60</sup> | ●<sup>33</sup> | ●<sup>33</sup> | ●<sup>3,4,28</sup> | ●<sup>3,4,28,52</sup> | ●<sup>53,54,57</sup> |
| **nci60<sup>29</sup>** | ●<sup>33,34,51</sup> | ●<sup>34</sup> | ●<sup>20</sup> | ●<sup>34</sup> | ●<sup>34</sup> | ●<sup>29</sup> | ●<sup>29,52</sup> | ●<sup>53,54,57</sup> |
| **prism<sup>30,31</sup>** | ●<sup>33,34,51</sup> | ●<sup>34</sup> | ●<sup>20</sup> | ●<sup>34</sup> | ●<sup>34</sup> | ●<sup>30</sup> | ●<sup>30,52</sup> | ●<sup>53,54,57</sup> |
| **beataml<sup>39,40</sup>** | ● <sup>39,40</sup> | ● <sup>39</sup> | ●<sup>40</sup> |  | ● <sup>39</sup> | ● <sup>39</sup> | ● <sup>39</sup> | ●<sup>53,54,57</sup> |
| **pancreatic<sup>37</sup>** | ●<sup>37,61</sup> | ●<sup>37,61</sup> |  | ●<sup>37</sup> | ●<sup>37</sup> | ●<sup>37</sup> | ●<sup>37,52</sup> | ●<sup>53,54,57</sup> |
| **colorectal<sup>35</sup>** | ●<sup>35</sup> | ●<sup>35</sup> |  | ●<sup>35</sup> | ●<sup>35</sup> | ●<sup>35</sup> | ●<sup>35,52</sup> | ●<sup>53,54,57</sup> |
| **liver<sup>38</sup>** | ●<sup>38</sup> | ●<sup>38</sup> | ●<sup>38</sup> | ●<sup>38</sup> | ●<sup>37</sup> | ●<sup>38</sup> | ●<sup>38,52</sup> | ●<sup>53,54,57</sup> |
| **sarcoma<sup>36</sup>** | ●<sup>36</sup> | ●<sup>36</sup> |  |  | ●<sup>36</sup> | ●<sup>36</sup> | ●<sup>36,52</sup> | ●<sup>53,54,57</sup> |
| **bladder<sup>16</sup>** | ●<sup>16</sup> | ●<sup>16</sup> |  | ●<sup>16</sup> | ●<sup>16</sup> | ●<sup>16</sup> | ●<sup>16,52</sup> | ●<sup>53,54,57</sup> |
| **mpnst<sup>62,63</sup>** | ●<sup>62,63</sup> | ●<sup>62,63</sup> | ●<sup>62,63</sup> | ●<sup>62,63</sup> | ●<sup>62,63</sup> | ●<sup>62</sup> | ●<sup>52,62</sup> | ●<sup>53,54,57</sup> |
| **novartis<sup>41</sup>** | ●<sup>41</sup> | ●<sup>41</sup> |  | ●<sup>41</sup> | ●<sup>41</sup> | ●<sup>41</sup> | ●<sup>41,52</sup> | ●<sup>53,54,57</sup> |
| **hcmi<sup>18</sup>** | ●<sup>63</sup> | ●<sup>64</sup> |  | ●<sup>64</sup> | ●<sup>64</sup> |  |  |  |
| **cptac<sup>55,65</sup>** | ●<sup>55,65</sup> | ●<sup>55,65</sup> | ●<sup>55,65</sup> | ●<sup>55,65</sup> | ●<sup>53,63</sup> |  |  |  |

## Methods

### Data sources

CODERdata is comprised of 18 total datasets described in Table 1. 16 of these are molecular measurements with matched drug response while 2 additional datasets contain only molecular data. Each dataset is downloaded and processed through our automated build process, dubbed coderbuild, described below and depicted in Figure 1.

**Figure 1:**
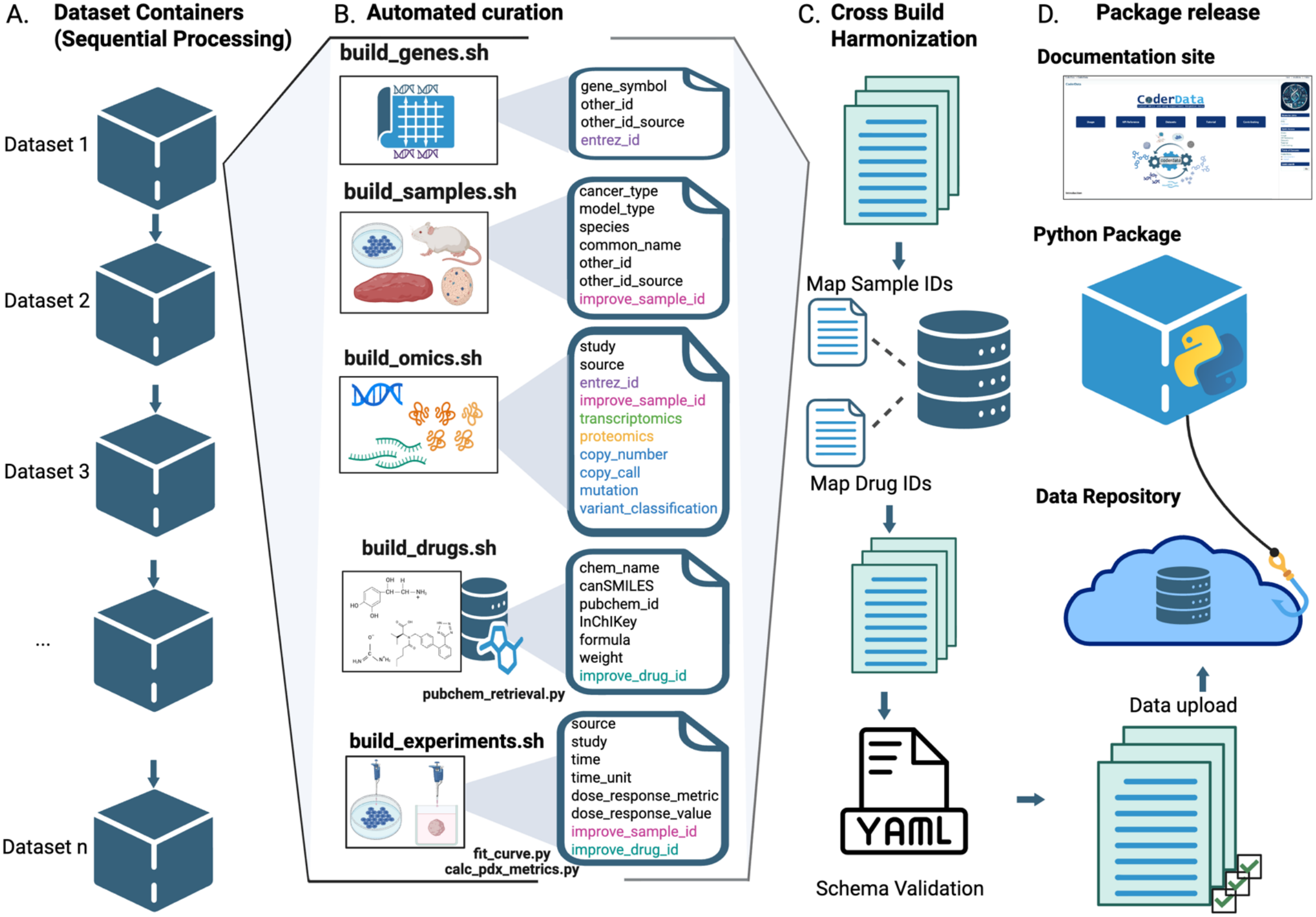
Build process and schema. The coderbuild process is standardized and sequential (A) so each dataset’s build process uses the same wrapper scripts (B) to produce the same outputs. The datasets are harmonized, mapped, and validated with static IDs across builds (C) prior to data and package release (D).

Coderbuild retrieves all eight-cell line drug response data sets from published catalog studies that have been used previously for computational modeling and analysis. This includes the Cancer Cell Line Encyclopedia 2019 release (ccle),^20–22^ the Cancer Therapeutics Response Portal version 2 (ctrpv2) dataset released in 2015^23–25^, data from the Finnish Institute of Molecular Medicine (fimm)^26^ published in 2016, the Genentech Cell Line Screening Initiative (gcsi) ^27^, two datasets from the Sanger Institute Genomics of Drug Sensitivity in Cancer initiative (gdscv1, including data from 2009-2015, and gdscv2 which includes data after 2015 with an updated assay) ^3,28^, drugs screened from the National Cancer Institute ‘NCI60’ initiative (nci60)^29^, and the Profiling Relative Inhibition Simultaneously in Mixtures (prism) dataset from the Broad Institute, released in 2020^30,31^. Retrieval of all cell line drug response data relies on the PharmacoGx^32^ package with the exception of the NCI60 dataset, which is downloaded directly from the NCI Developmental Therapeutics Program.

Despite the diversity of drug response datasets on cancer cell lines, most studies use one of two different sources of cancer cell line molecular measurements, the Wellcome Sanger Institute^33^ (Sanger) or the Dependency Map portal (DepMap) ^34^. Therefore, to maintain the results published in previous studies, we ensured that coderbuild maps drug response studies with the respective molecular measurements used in the original publication: gdscv1 and gdscv2 to the Sanger dataset and the other six cell lines datasets to DepMap (Figures 2-3).

**Figure 2:**
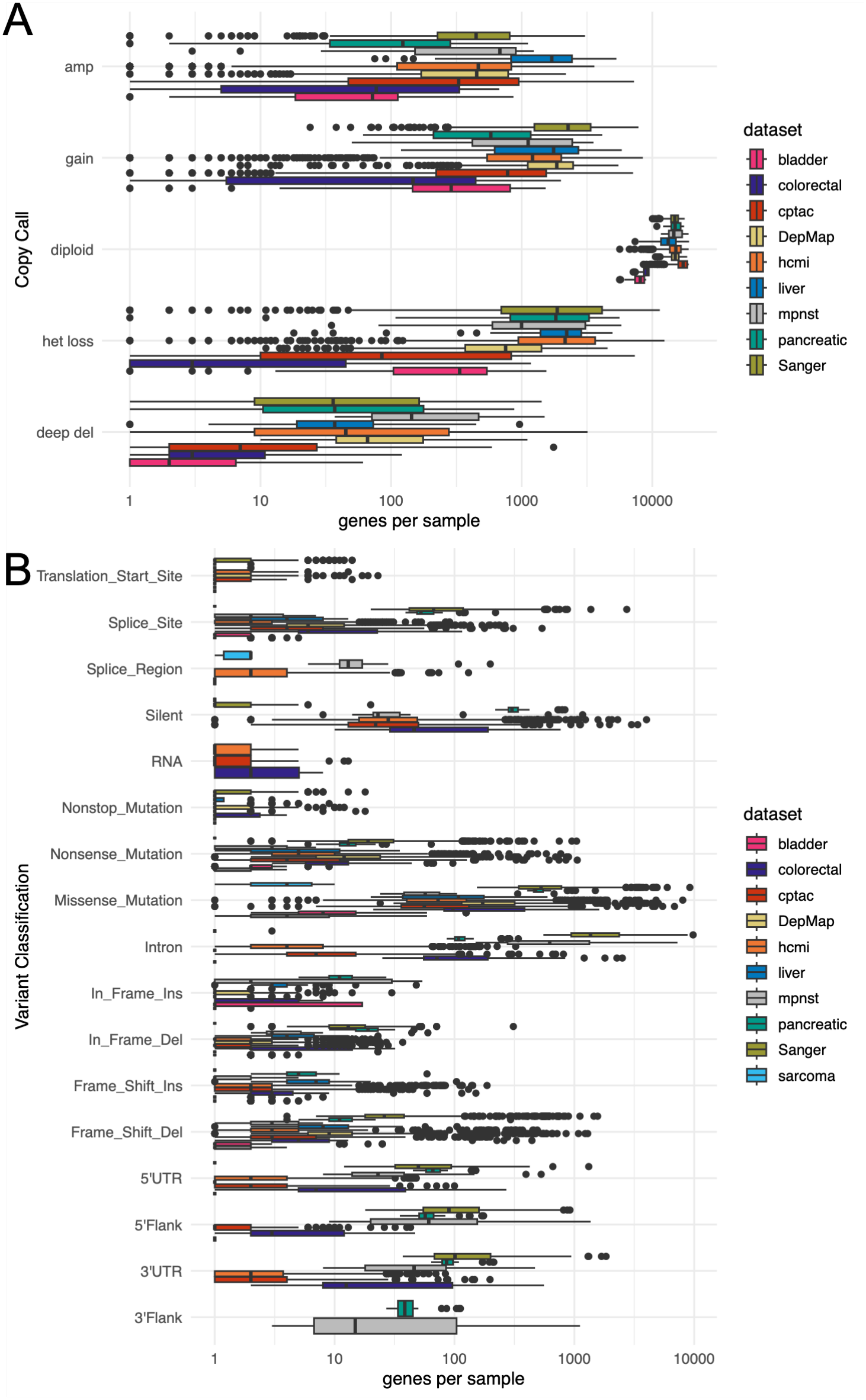
Categorical molecular data measured across datasets. (A) Number of genes (x-axis) with one of the five copy number calls (y-axis) across the nine data sources. *In vitro* cell line datasets were either derived from DepMap (yellow) or Sanger (light green). (B) Representation of the 17 variant classifications (y-axis) captured across CODERData by dataset. X-axis represents the number of genes per sample with a particular classification.

**Figure 3:**
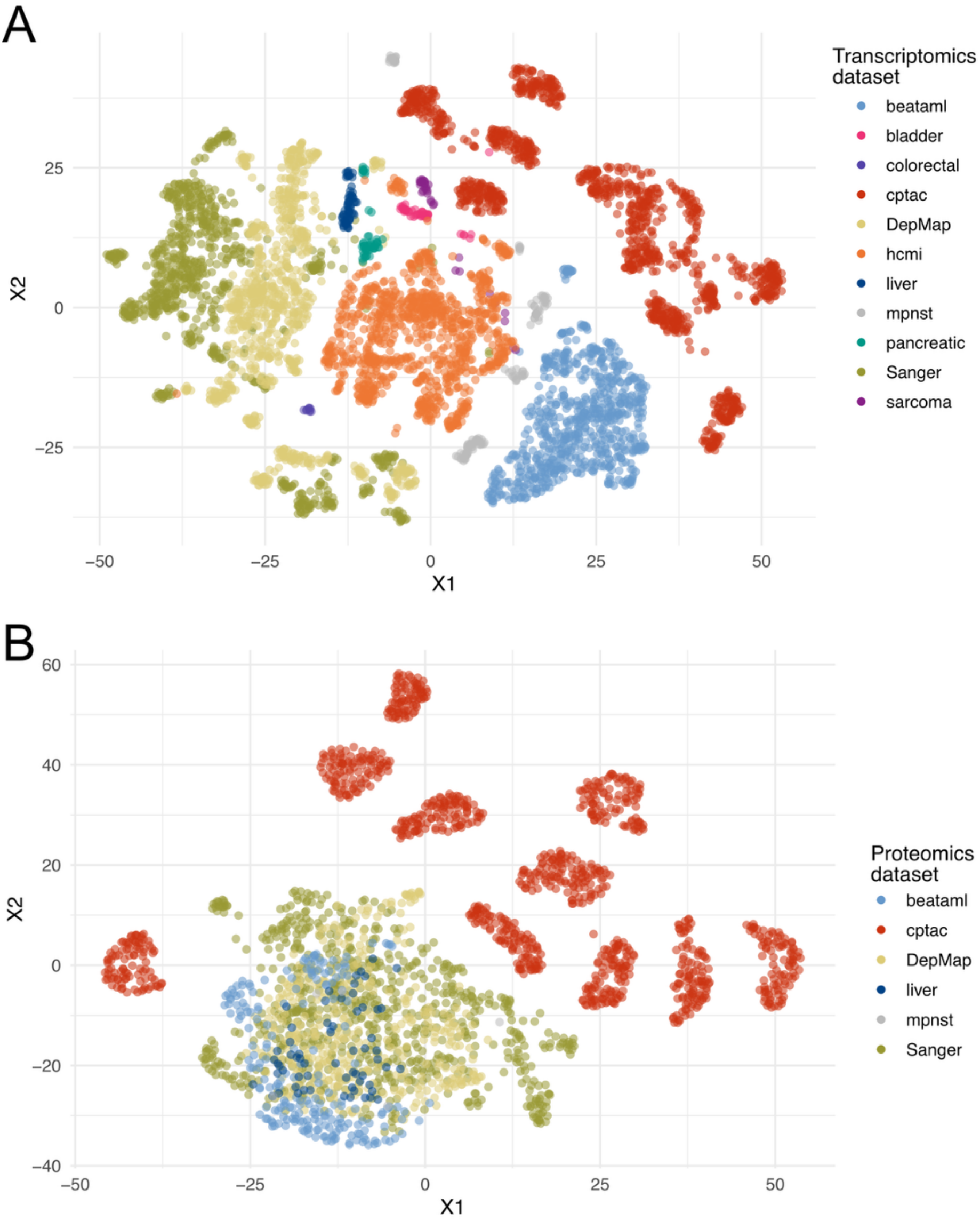
Distribution of omics measurements after processing. (A) UMAP visualization of log2(TPM) values of samples colored by dataset. (B) UMAP visualization of proteomics values colored by dataset.

In addition to the eight cell line datasets, coderbuild incorporates eight more drug response datasets that were gathered either from the primary published source or through communication with the authors. These include five datasets from patient or xenograft-derived organoids (PDO/XDO) representing bladder cancer (bladder)^16^, colorectal cancer (colorectal), sarcoma^36^, pancreatic cancer (pancreatic)^37^, and liver cancer (liver)^38^. Additionally, we collected one *ex vivo* drug screening dataset from Acute Myeloid Leukemia patients (BeatAML)^39,40^, and two patient derived xenograft (PDX) datasets: one from Novartis Institutes for Biomedical Research (novartis)^41^, a collection of PDX models from the Novartis PDX Encyclopedia transferred to the Dana Farber Cancer Institute; and one from our own work in a malignant peripheral nerve sheath tumors (MPNST)^42^, a dataset that includes PDX models and PDX-derived microtissues derived from samples from the NF1 Biobank hosted at Johns Hopkins University^43,44^. In cases where files were not automatically downloaded by our build process, we requested the files directly and put them onto a protected folder in the Synapse repository (syn54032753) for facile download and processing.

Finally, coderdata collects two additional publicly available datasets with only molecular measurements. First, we included data from the Human Cancer Models Initiative (HCMI)^18^, which includes tumor tissue, organoids and cell lines for more than 20 annotated cancer types. Second, we added data from the Clinical Proteomic Tumor Analysis Consortium (CPTAC), that profiles 10 different cancer types across genomics, transcriptomics, and proteomics. These were downloaded using tools specifically built for the resources, including the Genomic Data Commons download tools^45^ and the cptac python package^46^.

### Molecular measurements and reprocessing

Given the diversity of data source and the underlying data processing, each molecular measurement type was standardized from their varied published formats to a common representation, and all genes are mapped to Entrez gene identifier.

*Copy number* variation values are captured per gene at both the numeric level and as a categorical call (e.g. diploid or gain). Numerically each value represents the log_2_(CN +1) where CN is the genomic copy number relative to the sample’s ploidy (typically 2). This follows the standards established by DepMap to enable a value of 1 to correspond to diploid (normal) copy number and 0 to a complete loss. Each value is also assigned a discrete copy call: deep deletion where the numeric value is less than 0.52, heterozygous loss when the value falls between 0.52 and 0.73, diploid when the value falls between 0.73 and 1.21, gain when the value is between 1.21 and 1.42, and amplification when the value is ≥ 1.42^47^. Agreement across datasets is depicted in Figure 2A.

*Mutation* variant calls often vary based on the pipeline used to call the mutations. We therefore focused the set of mutations annotated in CODERData to a limited vocabulary based on the GATK processing pipeline^48^ including 24 different possible values. Those variant call with terms that were not included in our vocabulary were excluded from the published data. Those included are shown in Figure 2B.

*Transcriptomics* values are converted to transcripts per million (TPM) from the data reported by each source, such as raw read counts (BeatAML), FPKM (Novartis, Bladder) or log2(TPM+1) (DepMap). When published data were mapped to transcripts, we calculated the gene TPM value as the sum of TPM for all transcripts mapped to that gene. Values from the source dataset that failed to map to an Entrez gene identifier were removed. Distribution of samples by dataset is shown in Figure 3A.

*Proteomics* values vary across datasets as Data Dependent Acquisition (DDA) mass spectrometry measurements require normalizing to an internal reference control. As such, we did our best to ensure that measurements were a) on a log2 scale normalized (either with straight mean normalization or z-score) to a within dataset average, and then b) median centered by sample. Distribution of samples with available proteomics is shown in Figure 3B.

### Drug response harmonization

To create a single summary of sample sensitivity to each drug, coderdata consumes, from each individual dataset (except sarcoma, where only a single viability measurement was available), a series of drug doses (e.g. 0.01 or 2.5 nM up to 10 or 100µM) and corresponding viability measurements, and matching viability of untreated controls. Each dose-response experiment is fit to a Hill equation, and all measurements are derived from the fitted curve, similar to what has been done previously^49^. The overall effect of the drug is represented by the Area Under the dose response Curve (AUC), with a lower value indicating higher drug potency. A second version of the AUC, fit_AUC, accounts for differences in drug measurements across experiments by using a fixed dose range (100 µM down to .1nM) which is extrapolated when doses don’t fit the fixed range. The Hill equation also allows us to estimate the concentration at which 50% of the sample was viable relative to the control (IC50), the curve parameters (fit_hs, fit_einf, fit_ec50), and goodness of fit measurements (fit_r2, fit_ec_50_se). Finally we also calculate the Area Above the Curve (AAC) as well as the drug sensitivity score (DSS) which has been shown to better represent drug response across samples^50^. These are all described in detail in Table 3 and shown in Figure 4A-B.

**Figure 4:**
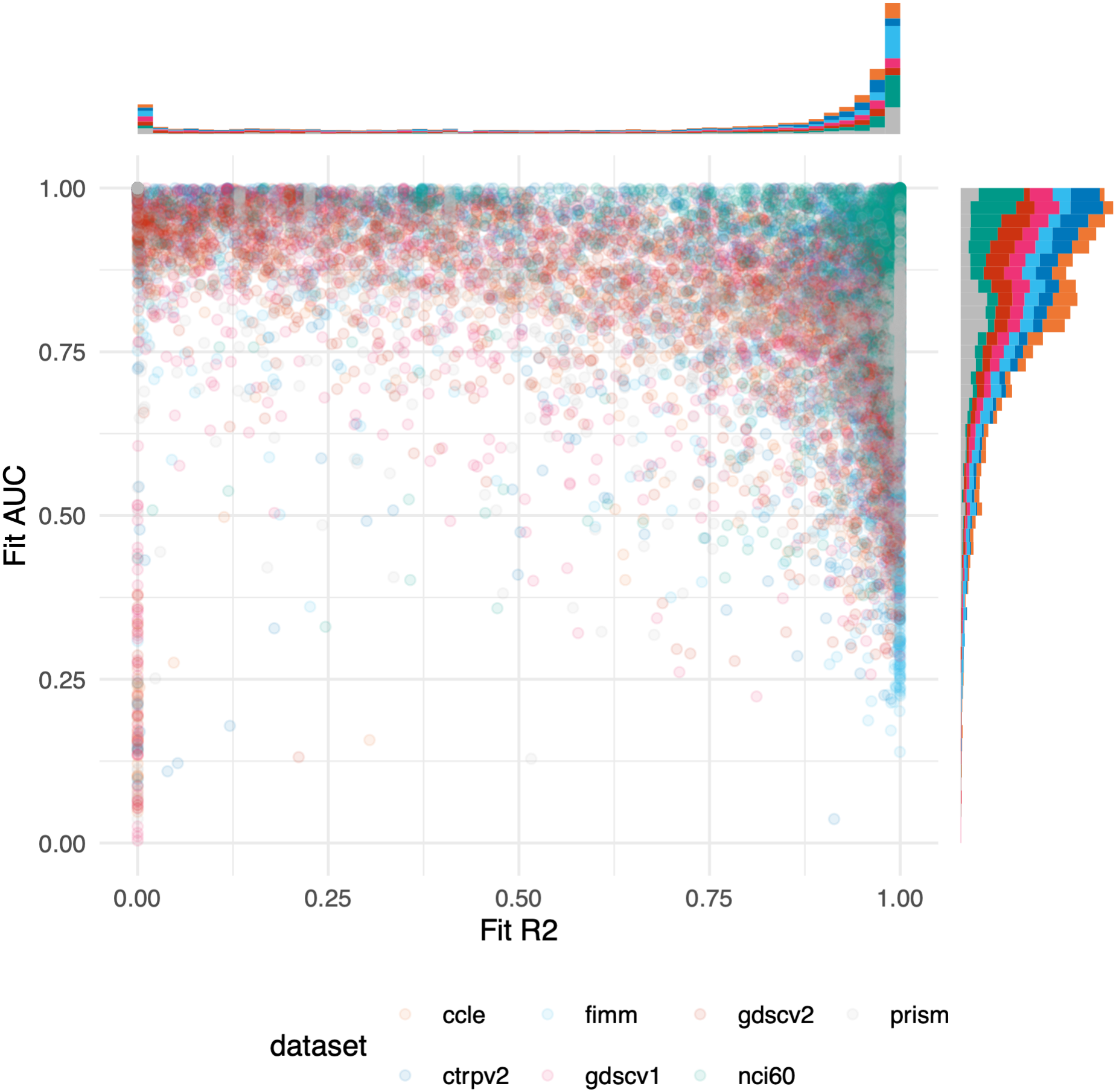
CoderData reliably harmonizes reported AUC values across datasets using curve fitting algorithm. Fit_AUC plotted against AUC (left panel) and fit R^2 (right panel) for 7 cell line datasets. Displayed are 2,000 randomly subsampled pairs per cell line. Marginal plots along the y- and x-axis show the distribution of points. Overall, we observe a high goodness of fit, i.e. AUC and fit AUC strongly correlated and more than xx% of fit_AUC values have a reported R2 of 0.9 or higher.

**Table 3:** Output of drug response processing. CoderData calculates drug curves for all datasets with dose response data, allowing values such as Fit_AUC *to be harmoniously compared between datasets. Patient derived xenografts have a separate set of metrics that measure tumor volume changes and categorical outcomes.* Fit_EC_50_SE and Fit_R^2^ are quality control metrics.

| **Metric** | **Metric type** | **Description** |
|---|---|---|
| **AUC** | Single Drug | Area under the fitted hill slope curve across all doses present. Lower AUC signifies lower levels of growth. |
| **Fit_AUC** | Single Drug | Area under the fitted hill slope curve across a common interval of -log10[M], where the molar concentration (M) ranges from 10<sup>-4</sup> to 10<sup>-10</sup>. |
| **AAC** | Single Drug | Area above the response curve; the complement value of AUC |
| **Fit_IC<sub>50</sub>** | Single Drug | The fitted curve prediction of the -log<sub>10</sub>M concentration required to reduce tumor growth by 50%. |
| **Fit_EC<sub>50</sub>** | Single Drug | The fitted curve prediction of the -log<sub>10</sub>M concentration at which 50% of the maximal effect is observed |
| **Fit_EC<sub>50</sub>SE** | Single Drug | Standard error of the fit_EC<sub>50</sub> estimate. |
| **Fit_Einf** | Single Drug | The fraction of cells that are unaffected even at an infinite dose concentration. Calculated as the lower asymptote of the hill slope function. |
| **Fit_hs** | Single Drug | The estimated hill slope binding cooperativity, calculated as the slope of the sigmoidal hill curve. |
| **Fit_R<sup>2</sup>** | Single Drug | Coefficient of determination between observed growth and the fitted hill slope curve, indicating goodness of fit. |
| **DSS** | Single Drug | A multiparametric dose response value, that takes into account control and treated cells, the Drug Sensitivity Score is described in Yadav et al., 2014 . |
| **mRECIST** | PDX | Disease status is classified into four categories: PD (progressive disease), SD (stable disease), PR (partial response), and CR (complete response). This is calculated as calculated Day 10 percent volume change (%ΔV) and its cumulative average response under the following methods: CR if best %ΔV < –95 % and avg < –40 %, PR if %ΔV < –50 % and avg < –20 %, SD if %ΔV < +35 % and avg < +30 %, otherwise PD. |
| **ABC** | PDX | Area between curves, the difference between the AUC of the control and the treated cells. |
| **TGI** | PDX | The tumor growth inhibition (TGI) between the control and treatment time-volume curves. |
| **LMM** | PDX | The resulting ‘time and treatment interaction’ in a linear mixed model with fixed effects as time and treatment and with patient as a random effect. This indicates how much the treatment changes the slope of log(volume) over time compared to the control. |

PDX drug sensitivity assays are measured differently: once a tumor is implanted in a cohort of mice and grows to a certain size, drug treatment at a fixed dose begins at a clinically-relevant concentration. The team then measures the tumor size via calipers over time and compares changes to the size of an untreated tumor with the same genetic original but in a different mouse cohort. Using the measurements of treatment time (plotted along an x-axis) and tumor size (along y-axis), we then compute several established PDX summary statistics, also depicted in Table 3.

### Sample identifier deduplication

To enable samples to be compared across datasets, we collected cell line metadata from Cellosaurus^51^, a universal reference of cell line data, to ensure that we are properly able to map cell lines from one dataset (e.g. DepMap) to another. For each dataset, we assign a single improve_sample_id to a specimen. We then add in other identifiers from the original data source as well as Cellosaurus and add these to the samples file under the ‘other_id’ and ‘other_id_source’ columns. The coderbuild process described below ingests one dataset at a time, passing the sample list from the previously processed dataset to the next. To keep identifiers stable across releases, we match each sample to the previous release by its source identifier, source, model type and alternative names; samples matching previous data are assigned the same ‘improve_sample_id’ value, and new samples are assigned sequentially higher identifiers. This mapping is published with each release (improve_sample_mapping.json), and each build is checked to ensure no identifier is shared between datasets (except for the same cancer models) or linked to more than one model types.

### Drug name standardization

To ensure that we are mapping compounds across various drug names, the coderbuild process extracts the chemical name from an experiment and uses it to query PubChem^52^ via its programmatic API. From this resource, we retrieve each compound’s SMILES string, InChIKey, molecular formula, molecular weight and any known synonyms. Each distinct structure (according to its SMILES string) receives one improve_drug_id. All known synonyms and the original query name are then mapped to the identifier as ‘chem_name’. Like our sample identifier mapping approach, each dataset is built with knowledge of the previous list of drugs so that, once an existing SMILES string match is identified in a new dataset, the chemical can be assigned the same improve_drug_id as was used previously. Compounds not found in PubChem are excluded from the dataset. Identifiers are kept stable across releases by matching structures to the previous release’s mapping (improve_drug_mapping.json). We then leverage the SMILES string to create a separate file for each set of drugs, called drug_descriptors.tsv, which includes the Morgan fingerprint (radius 2, 1,024 bits) calculated using the with RDKit^53^ python package and ∼1,600 drug descriptors generated with Mordred library^54^. Each build is checked to ensure that every improve_drug_id corresponds to a single SMILES structure, and every PubChem compound maps to a single identifier.

### CODERData federated build

Central to CODERData is a cross-dataset harmonization process dubbed *coderbuild* (Figure 1). This containerized build process standardizes the retrieval of input data, reprocessing for the values, and harmonization of the terms across the 18 datasets described in Table 1 so that it can be augmented with additional data sources as they become available.

We leveraged Docker to containerize the build process by creating a single container for each dataset. One container builds all cell line datasets, and each additional dataset has its own container. Each container consists of to four standardized build scripts (samples, omics, drugs, and experiments) called in sequence and writes up to 9 comma or tab-delimited files according to our established LinkML schema described in Table 4. Within each container, data are retrieved via the Synapse clients for Python and R, the Genomics Data Commons Data Transfer Tool^45^, PharmacoGx^32^, the CPTAC Python package^55^, or by direct download from the source repositories. The individual docker containers each download the dose response data and molecular measurements from their relevant sources described above and reprocesses them if necessary to capture the standard values for molecular measurements as well as the curve fit statistics. Documentation to add additional datasets (and rebuild locally) is documented on our website.

**Table 4:**
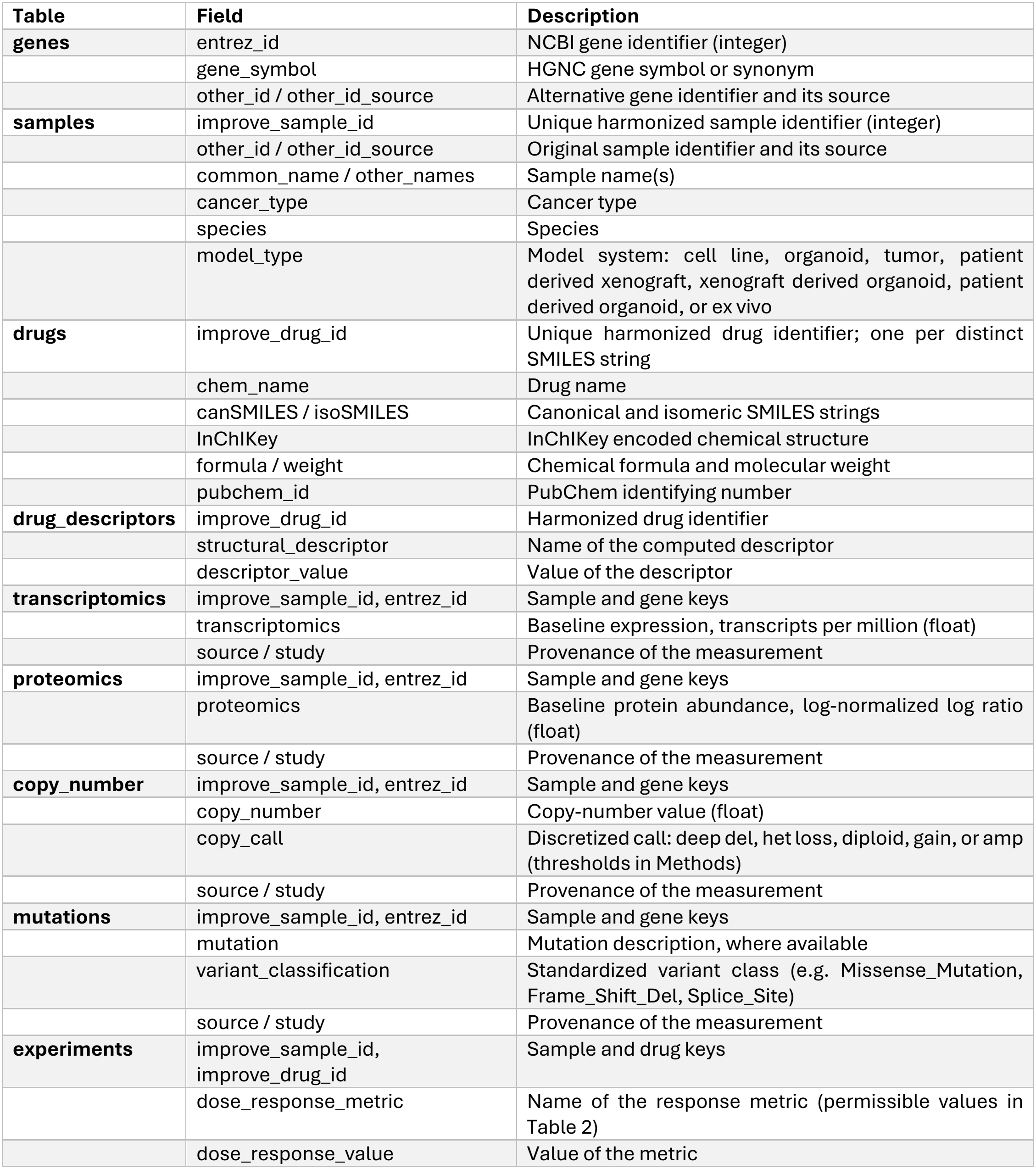
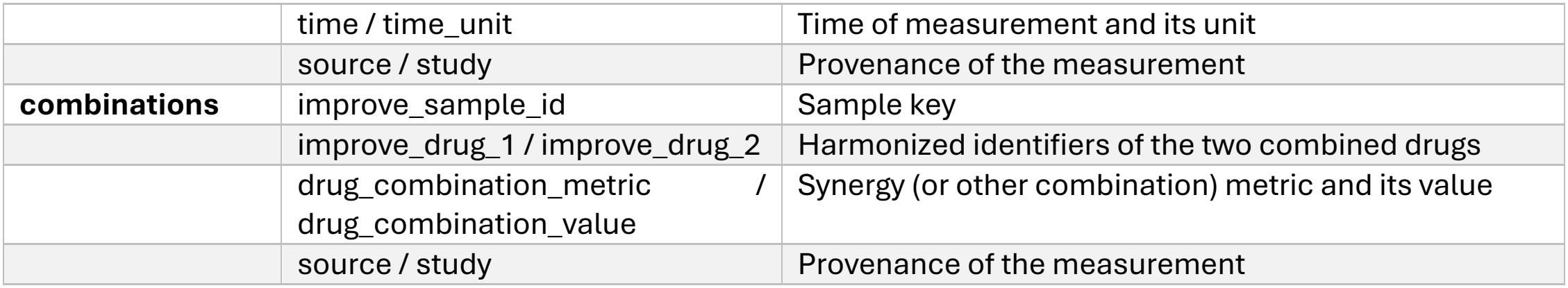
Fields in each harmonized table. Key fields (identifiers used to link tables) are listed first.

| **Table** | **Field** | **Description** |
|---|---|---|
| **genes** | entrez_id | NCBI gene identifier (integer) |
|  | gene_symbol | HGNC gene symbol or synonym |
|  | other_id / other_id_source | Alternative gene identifier and its source |
| **samples** | improve_sample_id | Unique harmonized sample identifier (integer) |
|  | other_id / other_id_source | Original sample identifier and its source |
|  | common_name / other_names | Sample name(s) |
|  | cancer_type | Cancer type |
|  | species | Species |
|  | model_type | Model system: cell line, organoid, tumor, patient derived xenograft, xenograft derived organoid, patient derived organoid, or ex vivo |
| **drugs** | improve_drug_id | Unique harmonized drug identifier; one per distinct SMILES string |
|  | chem_name | Drug name |
|  | canSMILES / isoSMILES | Canonical and isomeric SMILES strings |
|  | InChIKey | InChIKey encoded chemical structure |
|  | formula / weight | Chemical formula and molecular weight |
|  | pubchem_id | PubChem identifying number |
| **drug_descriptors** | improve_drug_id | Harmonized drug identifier |
|  | structural_descriptor | Name of the computed descriptor |
|  | descriptor_value | Value of the descriptor |
| **transcriptomics** | improve_sample_id, entrez_id | Sample and gene keys |
|  | transcriptomics | Baseline expression, transcripts per million (float) |
|  | source / study | Provenance of the measurement |
| **proteomics** | improve_sample_id, entrez_id | Sample and gene keys |
|  | proteomics | Baseline protein abundance, log-normalized log ratio (float) |
|  | source / study | Provenance of the measurement |
| **copy_number** | improve_sample_id, entrez_id | Sample and gene keys |
|  | copy_number | Copy-number value (float) |
|  | copy_call | Discretized call: deep del, het loss, diploid, gain, or amp (thresholds in Methods) |
|  | source / study | Provenance of the measurement |
| **mutations** | improve_sample_id, entrez_id | Sample and gene keys |
|  | mutation | Mutation description, where available |
|  | variant_classification | Standardized variant class (e.g. Missense_Mutation, Frame_Shift_Del, Splice_Site) |
|  | source / study | Provenance of the measurement |
| **experiments** | improve_sample_id, improve_drug_id | Sample and drug keys |
|  | dose_response_metric | Name of the response metric (permissible values in Table 2) |
|  | dose_response_value | Value of the metric |
|  | time / time_unit | Time of measurement and its unit |
|  | source / study | Provenance of the measurement |
| **combinations** | improve_sample_id | Sample key |
|  | improve_drug_1 / improve_drug_2 | Harmonized identifiers of the two combined drugs |
|  | drug_combination_metric / drug_combination_value | Synergy (or other combination) metric and its value |
|  | source / study | Provenance of the measurement |

As part of the harmonization effort, *coderbuild* checks for overlap of common samples (mainly cell lines that are repeatedly measured across datasets), drug identifiers, and gene names across datasets and aligns them to a unified identifier schema (improve_sample_id, improve_drug_id, and entrez_id respectively). To ensure data quality of the final harmonized datasets, we perform a final validation step ensuring adherence of the data to our LinkML schema^19^ (Figure 1c). Lastly, coderbuild uploads the data to a public repository hosted on FigShare^56^ where it can be downloaded directly or retrieved programmatically and further prepared for AI/ML applications, using coderdata python package (Figure 1d).

### Internal quality control and error checking

Given the number of steps required in the coderbuild process and the dependencies on online connectivity, we added two quality control checks to ensure that backend shifts in data sources or connectivity issues do not introduce errors in the dataset. First, we validate all files based on the LinkML^52^ schema summarized in Table 4. Records are linked across tables by three shared keys: every sample carries an improve_sample_id, which maps the samples table to all molecular and experiment tables; every distinct drug structure carries an improve_drug_id, which maps the drugs, drug_descriptors, experiments, and combination (unique to the MPNST dataset – see Data Records) tables; and molecular measurements carry entrez_ids, which map to the genes table. Because these identifiers are assigned consistently across all datasets, records for the same gene, drug, or model can be compared directly across sources. Secondly, we check the data files themselves for inconsistencies that a row-level schema cannot detect. Here we check for missing or mis-mapped identifiers, drug identifiers with multiple structures, values outside of expected ranges, duplicated values, and large changes relative to previous releases.

## Data Records

The latest version (2.4.0) comprises 135 files totaling 3.7 GB and holds the harmonized omics and drug-response tables for the datasets listed in Table 1 together with a small set of shared reference files.

Omic type data are compressed comma-delimited files, samples files are uncompressed comma delimited files, and drug, drug descriptor, experiments and combinations files are all compressed, tab-delimited due to the use of commas in some of the drug names. Files are organized by a consistent naming convention as follows: [dataset_name]_[datatype], such that all tables belonging to a dataset share the same prefix (for example, ccle_samples.csv, ccle_transcriptomics.csv.gz, and ccle_experiments.tsv.gz).

The files listed for each dataset are depicted in Table 2, along with four standalone files: genes.csv.gz, a gene dictionary with Entrez identifiers, improve_sample_mapping.json.gz that maps harmonized sample identifier to previous coderdata versions, improve_drug_mapping.json.gz that maps harmonized drug identifier to previous coderdata versions, and validation_summary.json.gz which holds the quality control checks before release. The MPNST dataset specifically contains a unique file recording observed drug effect values for drug combinations (mpnst_combinations.tsv.gz).

Despite the typical use of matrices in machine learning/AI applications, we opted to store CODERData files in long format to enable facile filtering and readability. This allowed for a streamlined LinkML schema that can be found at https://github.com/PNNL-CompBio/coderdata/blob/main/schema/coderdata.yaml and is summarized in Table 4. We then added functionality in the coderdata Python package to reformat the tables to meet a specific application, such as abundance-by-gene matrices for modeling purposes.

### Technical Validation

Given the diversity of data sources, each dataset was processed slightly differently to ensure that the data were on the same scale across sources. Given that each dataset was captured independently, often from processed data, complete harmonization was not possible. We document distinct differences across datasets below.

#### Omics data processing

We compared copy call, mutation calling, gene expression measurements, and proteomic measurements in separate figures. Figure 2A depicts the distribution of categorical copy number calls across datasets. As expected, most genes were assigned ‘diploid’ status with the fewest number of samples having genes with a ‘deep deletion’. Figure 2B depicts the 17 variant classes we assigned to the various mutational datasets we collected. Due to differences in data processing strategies, many datasets did not have the same annotations. For example, “3’ Flank” and “RNA” were only covered by two and three datasets respectively. We left these values in, however, to allow the user to filter on what variants they are interested in a particular dataset. Figure 3A depicts a UMAP visualization of the transcriptomics datasets. While we ensured that every dataset was on the same scale (transcripts per million), we avoided batch correction to retain as much of the original information as possible and leaving batch correction to the user if they desire. Figure 3B depicts a UMAP of the proteomics measurements provided. Given the relative nature of mass spectrometry measurements and similarities in normalization, most of the *in vitro* data overlap, which is an important consideration when trying to use proteomics across datasets.

#### Curve fitting statistics across datasets

We used a standardized script to recalculate statistics to capture the overall response of a particular sample to a drug. The *in vitro* and *ex vivo/*organoid data were all fit to a Hill equation over a fixed series of drug concentrations, thus allowing data across systems to be comparable. Figure 4 shows the outcome of this harmonization, as shows the AUC across the fixed concentrations (fit_auc) compared to the overall goodness of fit (R^2^). Overall Hill equation fitting produces reliable results (the majority of fitted AUC values have a high R^2^) and (2) that the majority of poor fits (low R^2^ values) predominantly correlated with high AUC values, likely explained by the drug being ineffective leading to a flat dose response curve.

## Usage Notes

As part of CODERData we have published a publicly available python API that is installable either directly from source code hosted on github or via pip / pypi (see also Code Availability) and includes a command line interface (CLI) that covers basic functionality to interact with the CODERData datasets. The CLI specifically includes functionality to get an overview and short description of all available datasets, and more importantly an easy way to retrieve individual subsets as well as a full dump of all data described in Data Records. The python API further includes advanced functionality to prepare the drug response data into AI/ML ready formats, including splitting and balancing functions to dynamically create training splits that can easily be included into bespoke user defined algorithms. Sample code how to retrieve, split and reformat data is shown in Figure 5.

**Figure 5:**
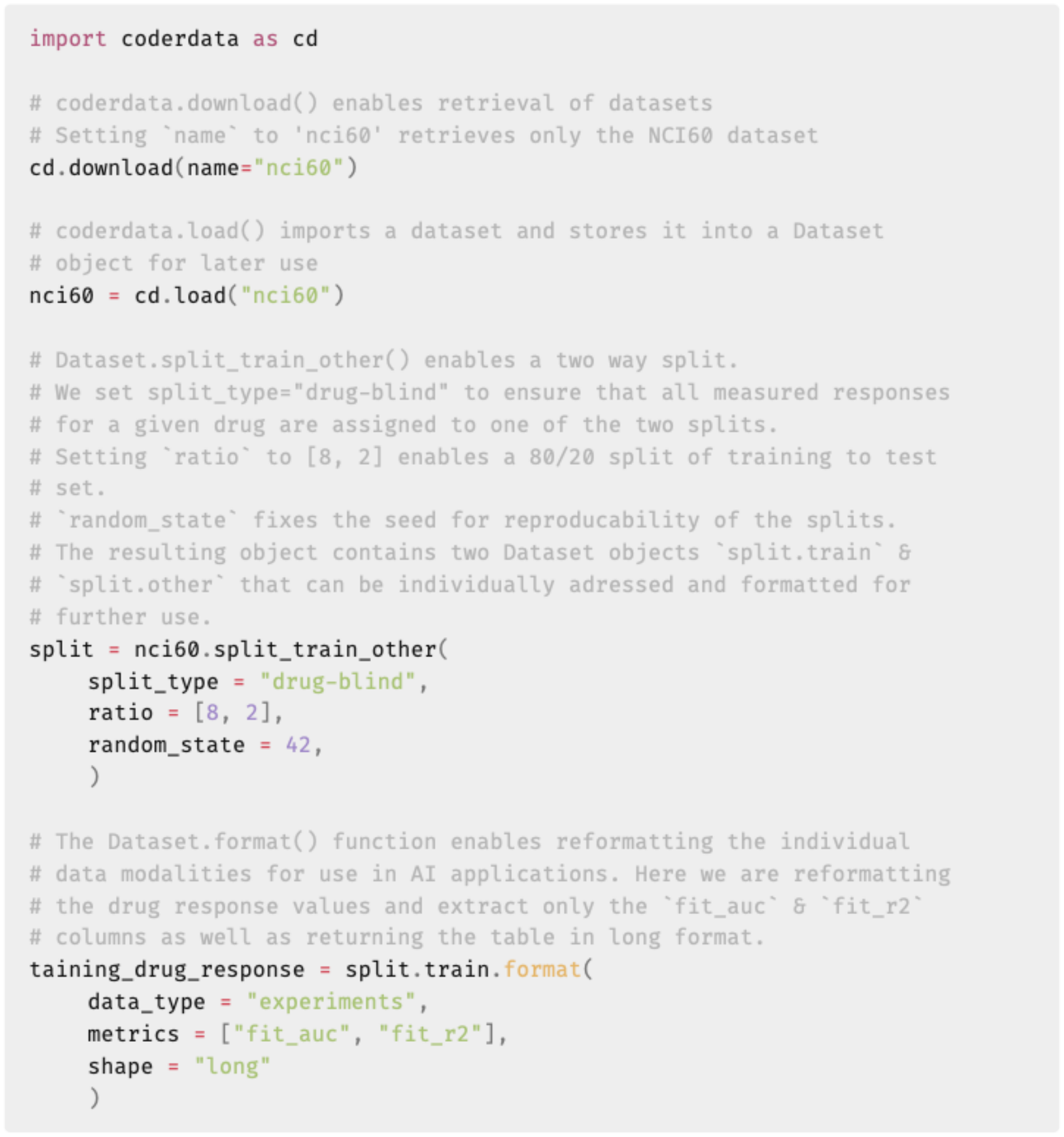
Sample python code utilizing the coderdata API to retrieve, split and reformat the NCI60 drug response data set.

## Data Availability

The CODERData dataset is available on Figshare at https://doi.org/10.6084/m9.figshare.33990850. All data can be accessed via the coderdata python package described above.

## Code Availability

The automated build process (coderbuild) and the coderdata python API are hosted on GitHub and available at https://github.com/PNNL-CompBio/coderdata. The coderdata API is also available as pip installable pypi package at https://pypi.org/project/coderdata/. Documentation for the build process and the API is available at https://pnnl-compbio.github.io/coderdata/.

## Acknowledgements

We would like to thank everyone that has deposited data into public repositories as without these efforts this work would not have been possible. PNNL is operated for the DOE by Battelle Memorial Institute under Contract DE-AC05-76RL01830.

## Author Contributions

**JJ:** Writing – original draft, Software, Data curation, Methodology. **YM:** Writing – original draft, Software, Methodology, Analysis; **NK:** Formal analysis, Writing; **SJ:** Formal analysis, Writing; **RF:** Data curation, Writing; **AI:** Data curation, Writing; **YZ:** Supervision, Writing - review & editing; **RW:** Funding acquisition, Conceptualization, Writing – review & editing; **SG:** Data curation, Software, Methodology, Conceptualization, Funding acquisition, Supervision, Writing – original draft

